# α-synuclein pathology induces subtle changes in visual circuit activity across cortical layers and over time in a mouse model of Lewy Body Dementia

**DOI:** 10.64898/2026.11.29.769331

**Authors:** Aye Theint Theint, Ninglong Zhang, Chao Peng, William Zeiger

**Affiliations:** Department of Neurology, David Geffen School of Medicine, University of California Los Angeles, Los Angeles, CA 90095, USA; Brain Research Institute, University of California, Los Angeles, Los Angeles, CA, USA; Molecular Biology Institute, University of California, Los Angeles, Los Angeles, CA, USA; Mary S. Easton Center for Alzheimer’s Research, University of California, Los Angeles, Los Angeles, CA, USA

**Keywords:** Lewy Body Dementias, Parkinson’s, visuoperceptual, α-synuclein

## Abstract

Visuospatial/perceptual impairments are common non-motor symptoms of Lewy body dementias (LBDs) and are associated with dysfunction in posterior cortical circuits, but the role of local α-synuclein (α-syn) pathology in driving these deficits remains unclear. We previously demonstrated that α-syn pathology in the primary visual cortex (V1) reduces activity in neurons with α-syn aggregates and alters population activity of layer 2/3 (L2/3) neurons without impairing visuoperceptual function up to six months post-injection (MPI). How α-syn pathology affects other cortical neuronal populations and whether these effects change with prolonged pathology progression remain unknown. We addressed these questions by investigating the effects of α-syn preformed fibrils (PFFs) injected into V1 on neuronal activity in layer 4 (L4). We also examined visual cortical circuit function in L2/3 at 11 MPI after prolonged exposure to α-syn pathology. Using in vivo two-photon (2P) calcium imaging, we found that L4 neurons in PFF-injected mice showed subtle, time-dependent changes in visually evoked activity, with a greater proportion of visually responsive neurons at 6 MPI compared to controls. Similarly, at 11 MPI, PFF-injected mice exhibited a greater percentage of visually responsive L2/3 neurons with reduced orientation selectivity compared to controls. These results extend our previous work, confirming that α-syn pathology is associated with subtle changes in visual cortical activity across different cortical layers and stages of pathology progression. Our data add to growing evidence that local α-syn pathology can lead to altered excitability in cortical circuits and support a causal role for α-syn pathology in cortical dysfunction in LBDs.

## Introduction

The Lewy Body Dementias, including Parkinson’s disease dementia (PDD) and Dementia with Lewy Bodies (DLB), are common neurodegenerative disorders characterized by both motor and non-motor symptoms^1–3^. Cognitive impairment is a core feature of DLB and is highly prevalent in Parkinson’s disease (PD), with 50–80% of patients developing cognitive impairment within 10–20 years of diagnosis^4–7^. The most affected domains include attention, executive function, and visuospatial and perceptual processing^2,6,8–10^. Visuospatial and perceptual deficits have been linked to dysfunction in posterior cortical regions, including the posterior parietal, posterior temporal, and occipital cortices, which exhibit selective hypometabolism and cortical atrophy in patients with PD^11–13^. Importantly, these posterior cortical impairments are more closely associated with cognitive decline and progression to dementia compared to impairments in other domains of cognition^9,11,13,14^.

PD and DLB are neuropathologically characterized by the progressive accumulation of α-synuclein (α-syn) in Lewy bodies and Lewy neurites^15–17^. In PD, α-syn pathology is frequently detected early in brainstem regions and later spreads to limbic and neocortical regions, including primary and higher order visual areas^18–20^, where its burden has been associated with cognitive impairment and dementia^21–23^. Likewise, widespread neocortical α-syn pathology is a defining pathological feature of DLB^2,24^. However, the relationship between neocortical α-syn pathology and cognitive dysfunction is variable. Some patients exhibit substantial neocortical pathology with relatively preserved cognition, whereas others develop marked impairment despite limited pathology^21,22,25–27^. These observations suggest that α-syn pathology alone may not be sufficient to drive cognitive symptoms and that additional factors may modulate vulnerability or resilience to α-syn-mediated circuit dysfunction.

We previously investigated the effects of α-syn pathology on neuronal activity and encoding of visual information in the primary visual cortex (V1) of mice^28^, a large posterior cortical area relevant for the visuoperceptual functions impaired in LBDs. Using local injection of α-syn pre-formed fibrils^29,30^ (PFFs) and longitudinal two-photon (2P) in vivo imaging we found that α-syn pathology was associated with reduced neuronal activity in neurons containing somatic α-syn inclusions and reciprocal alterations in local population activity but did not result in deficits in visuoperceptual dysfunction. In V1 α-syn pathology was more abundant in deeper cortical layers such as layer 5 (L5) and 6a (L6a), with significant pathology also present in layer 4 (L4). Previous studies using α-syn PFF mouse models have also demonstrated layer- and cell-type-specific patterns of cortical α-syn pathology. Following PFF injection into the striatum, α-syn aggregates preferentially accumulate in L5 of the secondary motor cortex^31^ and in L4 and upper L5 in somatosensory cortex^32^. Similarly, Khan et al. reported preferential accumulation of α-syn pathology in L5 of motor cortex and L4 of somatosensory cortex following cortical PFF seeding^33^. A spatial transcriptomic analysis of human PD, DLB and mouse PFF-injected cortical tissue identified excitatory intratelencephalic L4 and L5 neurons and Layer 6b (L6b) neurons as particularly vulnerable to the formation of α-syn inclusions^34^. Combining high resolution human structural neuroimaging with gene expression atlas data, Zarkali et al. recently found that cognitive decline in LBDs is specifically linked to regional reorganization of cortical cytoarchitecture. Interestingly, changes linked to LBD were most strongly correlated with the regional distribution of RORB-expressing L4 excitatory neurons, as well as with regional variation in L4 thickness, suggesting that vulnerability of cortical L4 neurons may contribute to the development of visuoperceptual impairments^35^. This is further supported by the fact that L4 neurons receive primary afferent inputs from the thalamus and play important roles in sensory processing of afferent visual information^36–38^. Together, these findings suggest that vulnerability to α-syn inclusion formation varies across cortical layers and neuronal subtypes, with L4 neurons identified as potentially of particular relevance for visuoperceptual impairments.

Beyond cell-specific risk factors, systemic factors also influence the risk for cognitive impairment in LBDs. Among these, aging is the strongest and most well documented risk factor for cognitive impairment in Lewy body disorders. Across multiple prospective cohort studies older age has been identified as an independent risk factor for cognitive decline and dementia in patients with PD^39–41^.The presence of mild cognitive impairment (MCI) is a well-established important risk factor for dementia, but even amongst PD patients with MCI age predicts likelihood of progression to dementia over time^7,42^. A clinicopathological study demonstrated that age at onset of PD was negatively correlated with time to major disability milestones, including dementia and visual hallucinations, which were further associated with greater cortical Lewy body pathology^43^. Consistent with these clinical observations, experimental studies using α-syn PFF mouse models have demonstrated important effects of aging. Aging has been shown to exacerbate α-syn pathology and promote its propagation following PFF injection, potentially through impaired clearance of pathological α-syn by senescent glial cells and persistent neuroinflammation^44–46^. In addition, the functional consequences of PFF-induced pathology have been shown to depend on age at injection, with greater spreading of pathology and reduced striatal dopamine release observed in 7 month old mice compared to 4 month old mice at 2 months post-injection (MPI)^47^. However, how aging influences α-syn-mediated neuronal dysfunction in cortical circuits remains poorly understood.

In this study, we sought to utilize our mouse model of posterior cortical α-syn pathology to investigate how cell-specific and systemic risk factors for cognitive impairment interact with α-syn to affect visual cortical circuit function. To determine if L4 neurons have a unique vulnerability to α-syn pathology, we first used 2P calcium imaging to longitudinally monitor changes in spontaneous and visually evoked neuronal activity from L4 neurons in V1 as α-syn pathology develops. To investigate potential effects of aging on visual cortical circuit function, in a separate cohort of mice we injected PFFs in V1 and then aged animals for 11 months before recording spontaneous and visually evoked neuronal activity. Across both cohorts of mice, we find subtle changes in circuit activity and a conserved phenotype of increased visually responsive neurons. This data reproduces the phenotype we observed in L2/3 neurons from young-adult mice and, together with other recent studies^31–33^, suggests increased excitability may be a conserved phenotype of α-syn-mediated circuit changes across cortical regions.

## Results

### Progression of α-syn pathology in young adult mice is associated with changes in population activity of L4 neurons in V1

To determine how the development of local α-syn pathology affects the activity of L4 neurons in V1, we injected PFFs into the left V1 of 7–12-week-old mice^28^ stably expressing the genetically encoded calcium indicator jGCaMP8s^48^ specifically in L4 excitatory cortical neurons (Scnn1a^49^-jGCaMP8s mice). Control mice were injected with the same volume of PFF vehicle (phosphate buffered saline). We also implanted a glass cranial window over V1 to facilitate 2P in vivo imaging. At 6 MPI, we performed immunofluorescence staining for α-syn phosphorylated at S129 (pS129) to assess seeding of aggregated α-syn pathology in the visual cortex. We observed pS129^+^ α-syn pathology across all layers of V1 (**Fig. 1a**), with a pS129^+^ area density of approximately 8 % in L4 and occasional Scnn1a-jGCaMP8s^+^ neuronal somata showing pS129^+^ pathology (**Fig. 1b**). To monitor the activity of L4 neurons, we performed 2P in vivo imaging of calcium signals evoked by drifting sinusoidal gratings in awake mice at monthly intervals from 3 to 6 MPI (**Fig. 1c**). We started imaging at 3 MPI because our prior work in L2/3 identified peak effects on neuronal activity in L2/3 at 4-5 MPI. Drifting grating stimuli spanned 8 directions (from 0 to 315°, at 45° intervals) and were presented in pseudorandom order to the right eye contralateral to the PFF injection site a total of 4 times for each direction. We then quantified the area-under-the-curve (AUC) of evoked responses to individual stimuli, the mean evoked response for each grating direction, direction selectivity (DSI), and orientation selectivity (OSI) (**Fig. 1d-e**). Neurons were classified as visually responsive by determining if their activity trace was significantly correlated to a trace of the displayed visual stimuli (see materials and methods). At 3 MPI, the percentage of visually responsive neurons was similar between control and PFF-injected mice (28.1 ± 2.1 and 25.4 ± 1.9 respectively; **Fig. 1f**). To assess for changes within and between groups over time, and to account for clustering of observations from hundreds of neurons within individual mice, we analyzed our data using linear mixed effects models^50^. At 4 MPI, there was a small but significant decrease in the percentage of visually responsive neurons in both groups of mice (**Fig. 1f**). This decline continued for controls at 5 and 6 MPI, whereas the decline was proportionally significantly smaller in PFF-injected mice at 5 MPI (**Fig. 1f**). The groups diverged further at 6 MPI, with the percentage of visually responsive L4 neurons increasing only in the PFF-injected mice (24.6% vs. 18.9% in PFF vs control mice, respectively, **Fig. 1f**). Other studies have reported higher percentages of visually responsive neurons in L4, up to 83% using 2P calcium imaging^36^. This study used more liberal criteria (a mean evoked response-amplitude >10% ΔF/F for any visual stimulus) for classifying cells as visually responsive. We reanalyzed our data using this metric and found 92.4% and 96.3% of L4 neurons in control and PFF mice at 3 MPI were classified as visually responsive (**Fig. S1**). However, we retained our method for classification as it is more statistically conservative and to maintain consistency with our previous study^28^.

**Figure 1:**
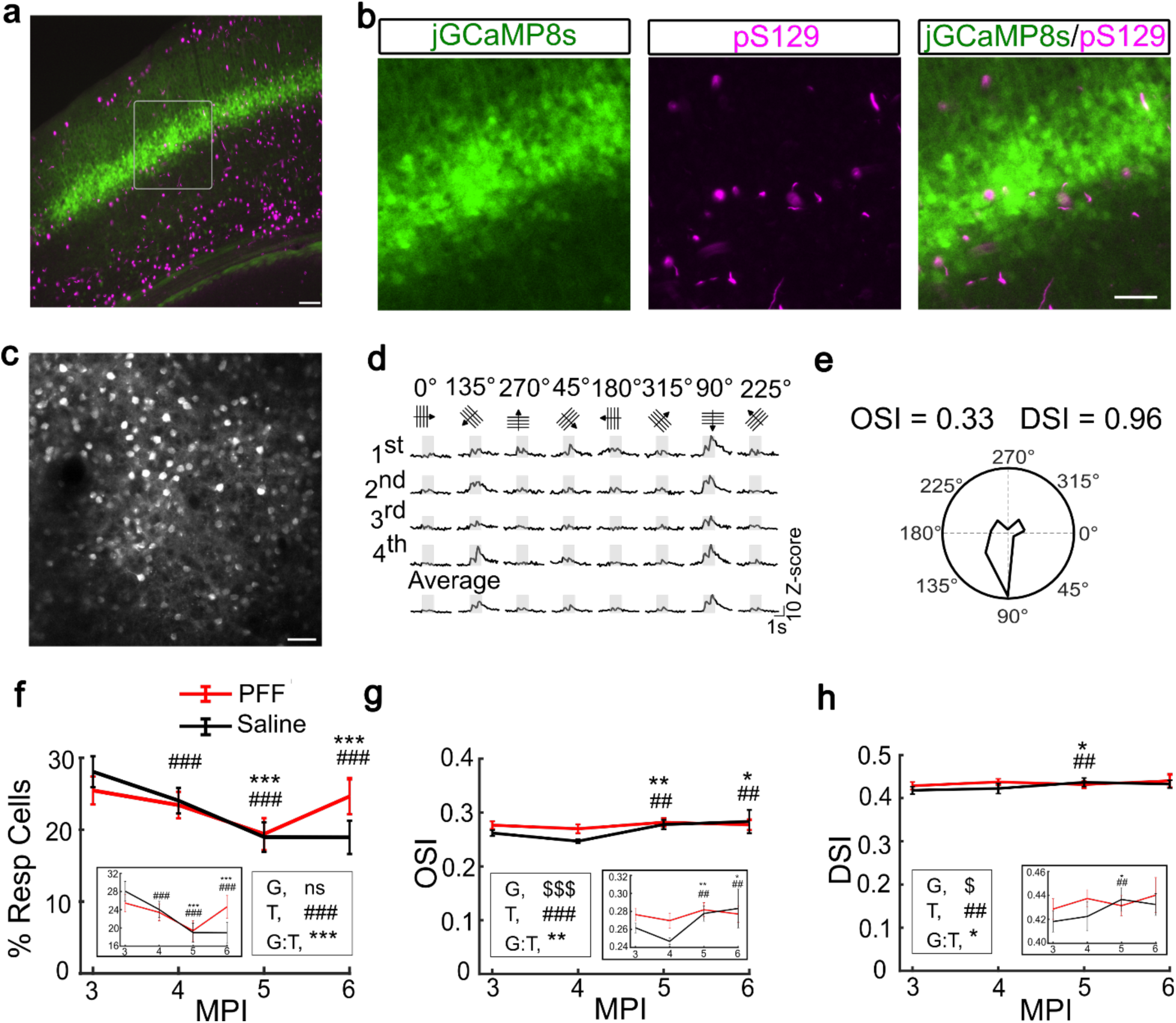
α-syn pathology causes subtle changes in visually evoked activity of L4 neurons over time. **a:** Representative image showing pS129^+^ α-syn aggregates (Magenta) together with jGCaMP8s (Green) in V1 from a coronal brain section from a PFF-injected Scnn1a-jGCaMP8s mouse at 6 MPI. The box indicates the magnified image shown in (*b*). Scale bar = 100 μm. **b:** Magnified immunofluorescence images from (*a*) of jGCaMP8s in L4 neurons (green, left), pS129^+^ α-syn aggregates (magenta, middle), and the merged image (right) in V1 from a coronal brain section from a PFF-injected Scnn1a-jGCaMP8s mouse at 6 MPI. Scale bar = 50 μm. **c:** Average projection image of 2P calcium imaging from L4 neurons at 3 MPI. Scale bar = 50 μm. **d:** Example of stimulus evoked calcium transients from one neuron. Orientation and direction of stimuli are indicated at the top. Gray shading indicates periods of visual stimuli (1 s long, 3 s interstimulus interval). Four individual trials with the trial averaged responses are shown for each stimulus. **e:** Polar plot summarizing normalized stimulus evoked responses from the same neuron from *d*. **f:** Percentage of visually responsive L4 neurons in V1 for control (gray) and PFF-injected (red) mice. GLME binomial model, ANOVA for fixed effects of group (G, *p* = 0.268), timepoint (T, ###, *p* = 9.94 x 10^-33^), and group-by-timepoint interaction (G:T, ***, *p* = 7.82 x 10^-25^). **g:** Mean orientation selective index (OSI) of L4 neurons in V1 for control and PFF-injected mice. LME model, ANOVA for fixed effects of group (G, $$$, *p* = 9.72 x 10^-8^), timepoint (T, ###, *p* = 2.25 x 10^-10^), and group-by-timepoint interaction (G:T, **, *p* = 6.38 x 10^-3^). **h:** Mean direction selective index (DSI) of L4 neurons in V1 for control and PFF-injected mice. LME model, ANOVA for fixed effects of group (G, $, *p* = 0.0487), timepoint (T, ##, *p* = 1.40 x 10^-3^), and group-by-timepoint interaction (G:T, *, *p* = 0.0347). Insets in f–h show the same data with an expanded y-axis to highlight subtle differences between groups.

The mean orientation selectivity and direction selectivity of neurons in control mice showed some small, variable changes over time (**Fig. 1g-h**). There were also significant group-by-timepoint interactions in the LME model indicating slightly different trajectories over time between control and PFF-injected mice, but the absolute magnitude of difference between groups was very small and not likely to be biologically meaningful (**Fig. 1g-h**). The timing of coordinated neuronal activity is essential for sensory coding^51^ and changes in synchronized activity can provide information about functional connectivity between neurons^51,52^. Alterations in neuronal synchrony have been observed in mouse models of Aβ deposition^53,54^, though changes were minimal in our previous study of L2/3 neurons in V1 in PFF-injected mice. To assess for network effects of α-syn pathology in L4 neurons, we analyzed neuronal synchrony by quantifying pairwise synchronicity and ensemble stability during visual stimuli presentation. Ensemble stability increased slightly at 4 and 6 MPI compared to 3 MPI in controls but decreased slightly at the same timepoints in PFF-injected mice (**Fig. S2a**). The greatest divergence between groups was at 6 MPI (0.42 ± 0.01 for control and 0.39 ± 0.01 for PFF-injected mice respectively), but the magnitude of this change was small (**Fig. S2a**). Control mice showed a slight increase in pairwise synchronicity over time from 4 to 6 MPI as well (**Fig. S2b**). There were also significant group-by-time differences in the LME model, indicating differing trajectories between control and PFF-injected mice from 4 to 6 MPI, with PFF-injected mice showing lower pairwise synchronicity at 4 and 6 MPI (**Fig. S2b**). Together, these results demonstrate that the development of cortical α-syn pathology leads to subtle population level changes in visually evoked activity of L4 neurons, with the most prominent change being an increase in visually responsive neurons in PFF-injected mice compared to controls at 6 MPI.

We next investigated “spontaneous” neuronal activity in mice during quiet wakefulness in the absence of visual stimuli. We recorded activity for 5 minutes and calculated the AUC of the entire z-scored calcium trace as a measure of total spontaneous activity, as well as the frequency and amplitude of individual calcium transients (**Fig. 2a**). Across the AUC, calcium transient frequency, and calcium transient amplitude similar patterns were observed over time. In control mice, there was a trend for a small increase in spontaneous activity metrics over time. In PFF-injected mice, spontaneous activity metrics tended to remain flat from 3 to 4 MPI, then increasing and finally ending slightly, but significantly higher compared to control mice at 6 MPI (**Fig. 2b-d**). Although statistically significant, the overall magnitude of difference was very small and unlikely to be biologically meaningful. To investigate the synchrony of spontaneous neuronal activity in PFF-injected mice, we quantified the percentage of pairs of active neurons with significantly correlated activity within each imaging field-of-view (FOV). The percentage of correlated cell pairs had slight fluctuations in both groups over time, without significant group-by-time interactions (**Fig. 2e-f**). Together, our data show that α-syn pathology is associated with a small, time-dependent increase in the percentage of visually responsive L4 neurons in V1, with minimal effects on spontaneous activity.

**Figure 2:**
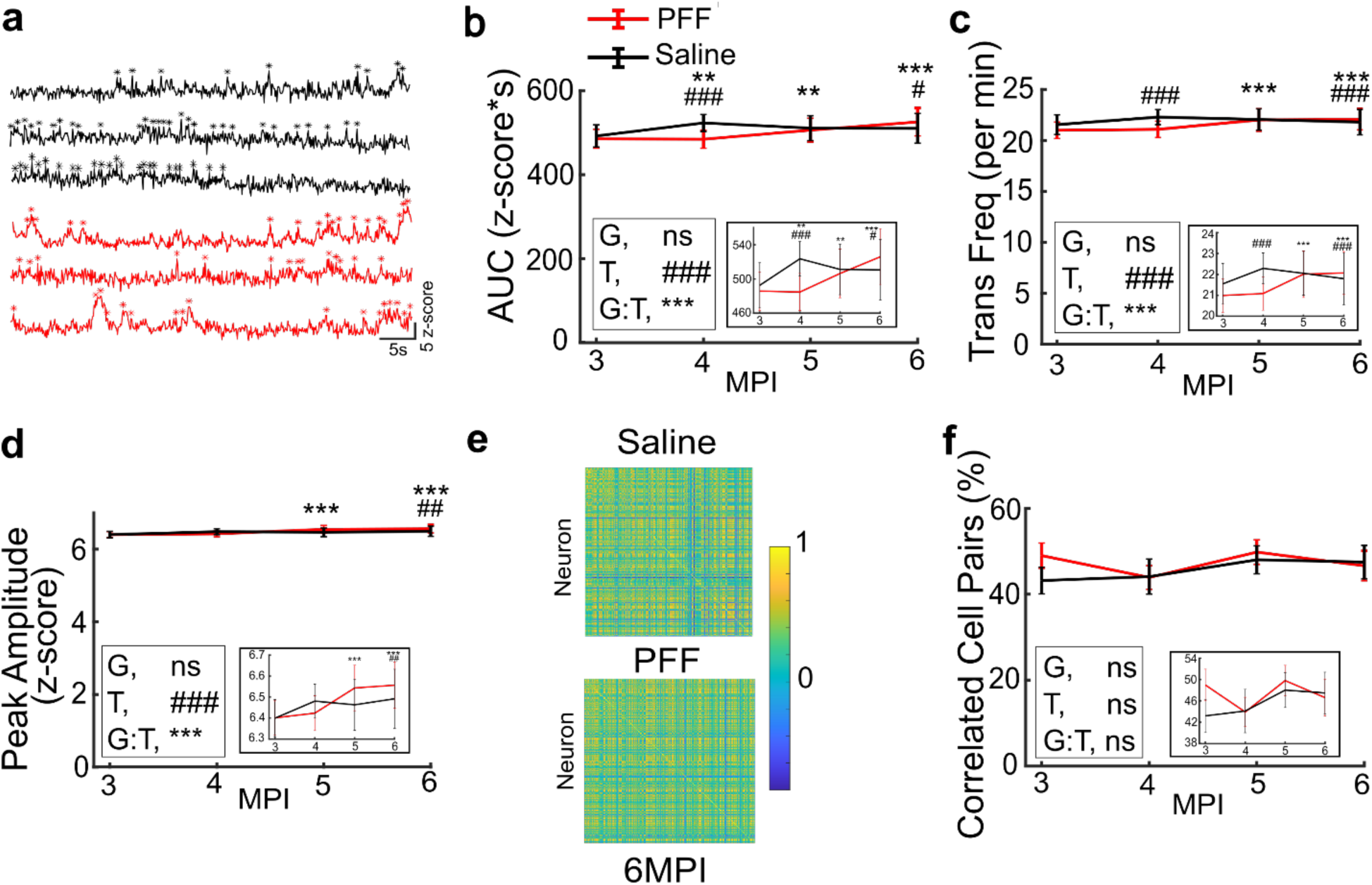
α-syn pathology causes minimal change in spontaneous activity of L4 neurons in V1 over time. **a:** Representative z-scored jGCaMP8s calcium fluorescence traces from control (black) and PFF-injected (red) mice at 6 MPI. Asterisks denote detected calcium transient peaks used for quantification in *c* and *d*. **b:** Mean AUC from the entire spontaneous activity trace from L4 neurons in PFF-injected or control mice. LME model, ANOVA for fixed effects of group (G, *p* = 0.362), timepoint (T, ###, *p* = 3.39 x 10^-18^), and group-by-timepoint interaction (G:T, ***, *p* = 1.07 x 10^-13^). Significance for individual coefficients for timepoint (T) or group-by-timepoint interaction (G:T), corrected using B & H method, are indicated over corresponding data points in *b-d,f* (# and *, *p* < 0.05; ## and **, *p* < 0.01; ### and ***, *p* < 0.001). Individual timepoints are means ± s.e.m for data in *b-d,f.* Insets in *b-d,f* show the same data with an expanded y-axis to highlight subtle differences between groups. **c:** Mean frequency of calcium transients (per minute) from PFF-injected or control mice. LME model, ANOVA for fixed effects of group (G, *p* = 0.161), timepoint (T, ###, *p* = 3.24 x 10^-17^), and group-by-timepoint interaction (G:T, ***, *p* = 1.08 x 10^-14^). **d:** Mean peak amplitude of calcium transients from PFF-injected or control mice. LME model, ANOVA for fixed effects of group (G, *p* = 0.507), timepoint (T, ###, *p* = 1.22 x 10^-7^), and group-by-timepoint interaction (G:T, ***, *p* = 1.31 x 10^-10^). **e:** Correlograms of pairwise correlations of calcium transients from a representative PFF-injected and control mouse at 6 MPI. The scale denotes the Pearson correlation coefficient. **f:** Mean percentage of correlated cell pairs from PFF-injected or control mice. LME model, ANOVA for fixed effects of group (G, *p* = 0.910), timepoint (T, *p* = 0.874), and group-by-timepoint interaction (G:T, *p* = 0.954).

### Prolonged progression of local α-syn pathology is associated with changes in population activity of L2/3 neurons in V1

In our prior study we monitored visual cortical circuit function up to 6 months after PFF injection^28^. To determine how the progression of α-syn pathology affects visual cortical circuit function at later stages, we injected PFFs into the left V1 of 7–12-week-old mice stably expressing the red-shifted genetically encoded calcium indicator jRGECO1a in excitatory cortical neurons. Control mice were injected with the same volume of PFF vehicle (phosphate buffered saline). At 13 MPI, we observed pS129^+^ α-syn pathology throughout V1 in immunostained brain sections, confirming persistent seeding of α-syn aggregates even long after PFF injections (**Fig. 3a**). Pathology was enriched in specific cortical layers, especially L5 and Layer 6 (**Fig. S3**). Although we did not perform a statistical comparison, the density of pathology is similar what we observed in younger mice at 6 MPI from our prior study^28^. We also performed longitudinal in vivo 2P calcium imaging of spontaneous and visually evoked neuronal activity from 11 to 13 MPI (**Fig. 3b-c, S4**). At 11 MPI, the percentage of responsive cells was similar to our previous study and to what has been reported in other studies using the Thy1-jRGECO1a transgenic mice^55,56^ (**Fig. 3e**). However, the percentage of visually responsive neurons declined dramatically (**Fig. S4a**) while the number/fraction of active cells increased (**Fig. S4b-c**) in both PFF-injected and control mice from 11 to 13 MPI. These potentially reflect reduced calcium indicator reliability over time and/or aged-related impairment of visual processing. Therefore, we focused our analysis on neuronal activity at 11 MPI. At 11 MPI, we found a significantly higher percentage of visually responsive L2/3 neurons in PFF-injected mice compared to controls (46.4 ± 2.4 and 34.1 ± 4.2 respectively; **Fig. 3e**). Visually responsive neurons in PFF-injected mice had significantly lower OSIs than controls (0.252 ± 0.017 and 0.303 ± 0.017 respectively; **Fig. 3f**) whereas DSIs (**Fig. S5a**), tuning widths (**Fig. S5b**) and the number/fraction of active cells (**Fig. S4b-c**) did not differ significantly between groups. These results, namely a higher percentage of responsive cells with lower OSI, are consistent with our findings from L2/3 neurons in younger mice at earlier stages of disease progression^28^.

**Figure 3:**
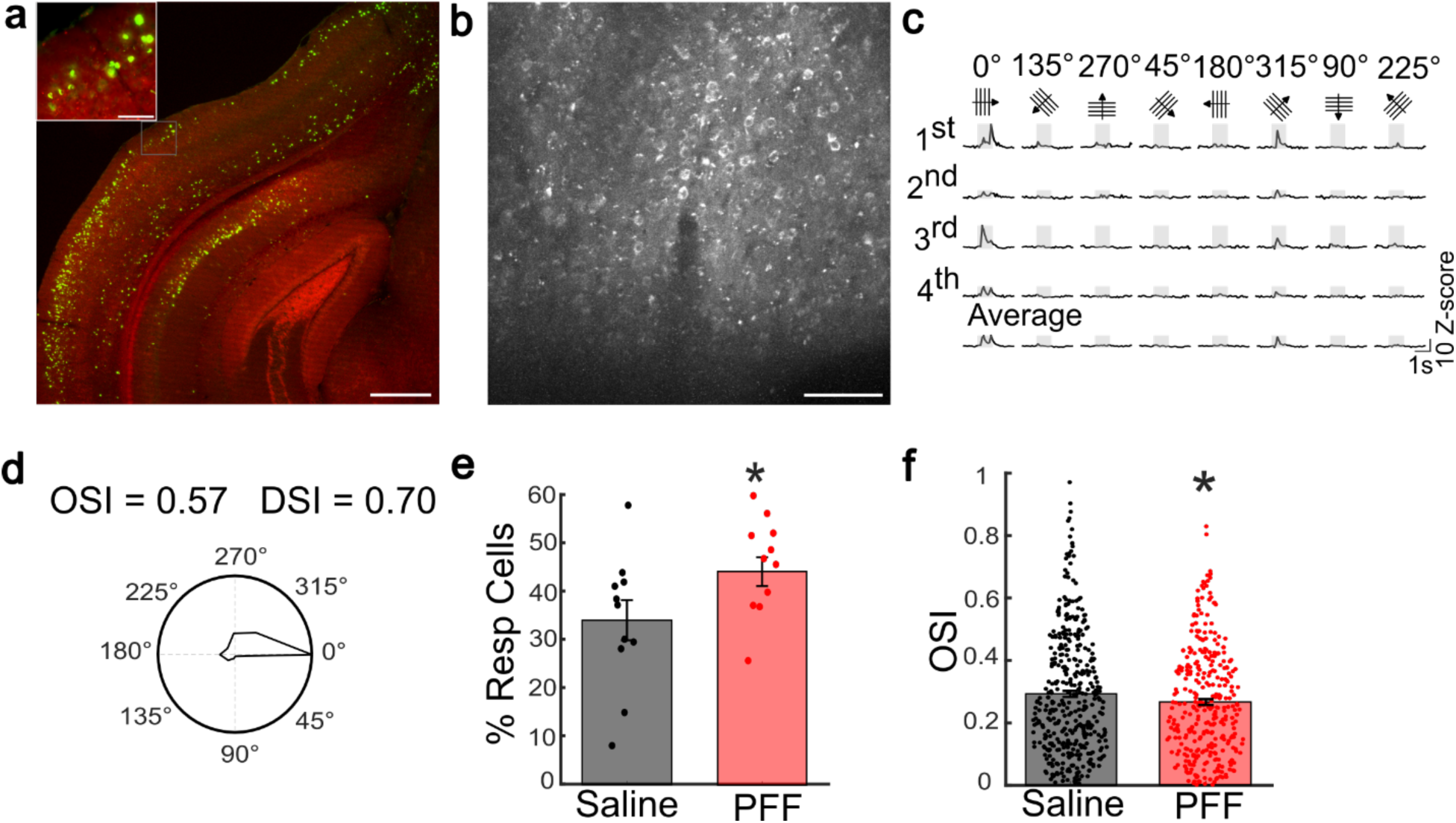
α-syn pathology leads to more visually responsive L2/3 neurons in V1 with lower orientation selectivity at 11 MPI. **a:** Representative image showing pS129^+^ α-syn aggregates (green) together with jRGECO1a (Red) in V1 from a coronal brain section from a PFF-injected Thy1-jRGECO1a mouse at 13 MPI. Scale bar: 500 μm. Inset from rectangular area shows morphology of pS129+ α-syn aggregates, scale bar: 60 μm. **b:** Average projection 2P microscopy image of L2/3 neurons expressing jRGECO1a in vivo at 11 MPI. Scale bar = 100 μm. **c:** Example of stimulus evoked calcium transients from one neuron. Orientation and direction of stimuli are indicated at the top. Gray shading indicates periods of visual stimuli (1 s long, 3 s interstimulus interval). Four individual trials with the trial averaged responses are shown for each stimulus. **d:** Polar plot summarizing normalized stimulus evoked responses from the same neuron from *c*. **e-f:** Percentage of visually responsive L2/3 neurons in V1 (*e*) and OSI (*f*) in control (gray, n = 11) and PFF-injected (red, n = 11) mice at 11 MPI. Two-sample, two-tailed *t* test, *p* = 0.0324 (*e*). LME model, ANOVA for fixed effects of group (G, *p* = 0.0448 in (*f*)). Dots shown for individual mice (*e*) and neurons (*f*).

We next investigated spontaneous neuronal activity in mice during quiet wakefulness in the absence of visual stimuli (**Fig. 4a**), again calculating the AUC of the entire calcium trace as well as the frequency and amplitude of individual calcium transients. None of these differed significantly between PFF-injected and control mice (**Fig. 4b-d**). Finally, we looked at spontaneous network activity, calculating the percentage of correlated cell pairs within individual imaging FOVs, and found no difference between PFF-injected and control mice (**Fig. 4e-f**). Together, these findings demonstrate that α-syn pathology is associated with persistent alterations in visually evoked activity of L2/3 neurons at 11 MPI, characterized by an increased proportion of visually responsive neurons and reduced orientation selectivity. These changes are consistent with and extend our previous observations at earlier timepoints, suggesting that the effects of α-syn pathology on visual cortical circuit function persist across different cortical layers and with more prolonged duration of exposure to α-syn pathology.

**Figure 4:**
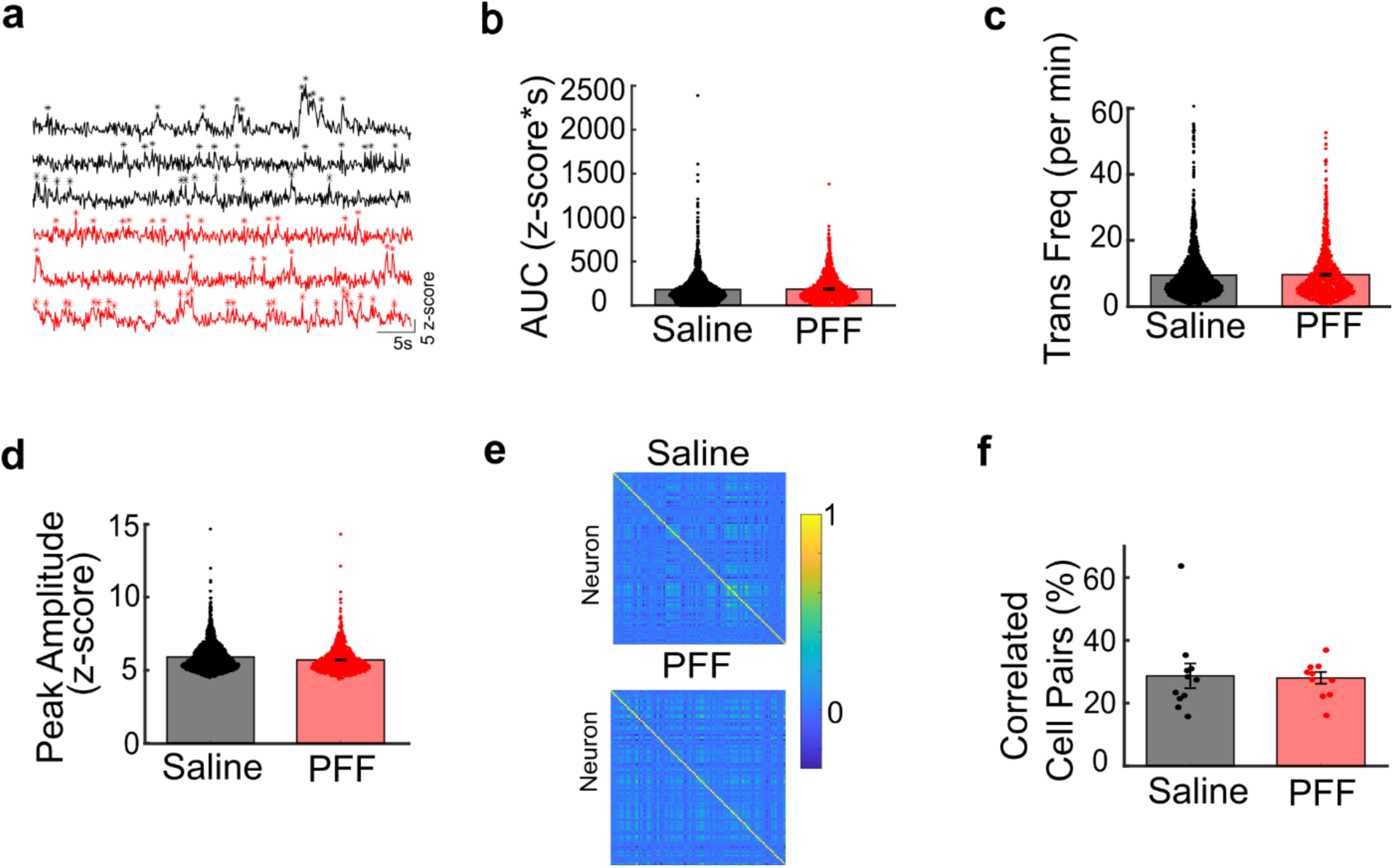
No change in spontaneous activity metrics of L2/3 neurons in V1 in mice with advanced α-syn pathology. **a:** Representative z-scored jRGECO1a fluorescence signal traces of spontaneous activity from control (black) and PFF-injected (red) mice at 11 MPI. Asterisks denote detected calcium transient peaks used for quantification in *c* and *d*. **b-d:** Mean AUC (*b*), transient frequency (*c*), and transient peak amplitude (*d*) in control (gray, n = 11) and PFF-injected (red, n = 11) mice at 11 MPI. LME model, ANOVA for fixed effects of group (G, *p* = 0.107 in (*b*), p = 0.694 (*c*) and p = 0.870 (*d*)) **e:** Correlograms of pairwise correlations of calcium transients from one saline-injected control and one PFF-injected mouse at 11 MPI. The scale denotes the Pearson correlation coefficient. **f.** Mean percentage of correlated cell pairs per imaging FOV in control (gray, n = 11) and PFF-injected (red, n = 11) mice at 11 MPI. Mann–Whitney U test, p = 0.699 (*f*). Dots shown for individual neurons (*b-d*) and mice (*f*).

## Discussion

Whether, and how, α-syn pathology affects cortical circuits to drive cognitive impairments in PD remains incompletely understood. In this study, we extended our previous work investigating this question, using PFFs to seed α-syn pathology directly in the posterior cortical circuits that are linked to visuoperceptual impairments in PD. We explored two factors that have been linked to vulnerability to circuit dysfunction and cognitive impairment, namely, cell type and disease progression. We first focused on excitatory neurons in L4. Excitatory neuronal populations in deeper cortical layers have been reported to show selective vulnerability to α-syn accumulation^31–35^. Consistent with this, we previously found that after PFF injections into V1, α-syn pathology was higher in deeper cortical layers^28^. Although pathology was highest in L5 and L6a, a recent study combining structural neuroimaging and transcriptomic analyses identified L4 excitatory neurons as drivers of cortical reorganization linked specifically to cognitive decline in LBDs^35^. Therefore, to examine the vulnerability of L4 neurons in V1 to α-syn pathology, we recorded their activity longitudinally over time after PFF injection. We found a higher percentage of visually responsive neurons at 6 MPI. We also observed group-by-time changes in other metrics of visually evoked activity (e.g. OSI, DSI) and spontaneous activity. However, these were inconsistent and of very small magnitude, so we presume they are unlikely to be biologically meaningful. We have not observed α-syn pathology in the dorsal lateral geniculate nucleus (dLGN) after PFF injection into V1. As the dLGN provides primary visual afferent inputs to L4, this suggests the effects we observed are a result of cortical α-syn pathology, rather than inherited from dysfunction upstream of V1^28^.

The increased proportion of visually responsive neurons in L4 in PFF-injected mice is similar to what we observed in our previous study of L2/3 neurons. There were some subtle differences between the layers, however. The increase in visually responsive neurons started earlier in L2/3, at 4-5 MPI, compared to 6 MPI in L4 neurons. In addition, changes in orientation selectivity, direction selectivity, and frequency of spontaneous calcium transients were more prominent in L2/3 neurons, though these were also of generally small magnitude. These data suggest that if anything, L2/3 neurons may be slightly more vulnerable to α-syn-mediated circuit changes. However, our experiments were conducted in different transgenic mouse lines expressing different calcium indicators, and thus, direct comparisons between the two layers are not possible. Future experiments which involve simultaneous imaging or electrophysiological recordings across multiple cortical layers would be valuable to determine whether α-syn pathology differentially affects visual processing across layers.

We next investigated how more prolonged exposure to α-syn pathology affects visual cortical circuit function. Cognitive impairment and dementia become increasingly prevalent with longer disease duration in patients with Parkinson’s disease. Longitudinal clinical studies have demonstrated that the cumulative incidence of dementia increases over the course of the disease, with a substantial proportion of patients developing dementia after 10–20 years of disease progression^4,57^. However, it remains unclear how more prolonged progression of pathology might modulate the effects of α-syn on visual cortical circuit function. To address this question, we aged mice for 11 to 13 months after PFF injection. At these advanced timepoints, we found a substantial burden of pS129^+^ α-syn aggregates in V1 long after initial seeding, likely reflecting ongoing local transmission of α-syn pathology. Recording neuronal activity from L2/3 neurons at 11 MPI, we found a greater proportion of visually responsive L2/3 neurons with reduced orientation selectivity in PFF-injected mice compared to controls (**Fig. 3e-f**). Spontaneous activity, however, remained largely unaffected even at this more advanced stage of pathology (**Fig. 4**).

Together, these findings suggest that cortical α-syn pathology produces persistent but relatively modest changes in neuronal population activity across distinct cortical layers, even after prolonged accumulation of α-syn pathology. These findings are consistent with the increased proportion of visually responsive neurons we observed in L2/3 neurons at earlier timepoints^28^, suggesting that α-syn-mediated circuit changes persist stably as disease progresses once established. Importantly, because our experiments examined mice at a later age and a longer interval following PFF injection, we cannot distinguish between the specific contributions of aging and duration of α-syn pathology exposure independently. Future studies comparing animals injected with PFFs at different ages and examined after the same duration of pathology progression would help disentangle how aging and disease progression independently affect α-syn-mediated circuit dysfunction.

Several limitations should be considered when interpreting our findings. Although we found changes in visually evoked activity in L4 neurons, we did not directly assess the relationship between intracellular α-syn burden and activity changes in individual L4 neurons. Consequently, we cannot determine whether an increased percentage of visually responsive neurons reflects altered activity in neurons with or without somatic α-syn inclusions, or both. In addition, our experiments relied on genetically encoded calcium indicators, including jGCaMP8s and jRGECO1a, to measure neuronal activity. Although calcium imaging is widely used as an indirect measure of neuronal activity, α-syn pathology may alter intracellular calcium handling, potentially confounding the interpretation of calcium signals. For example, impaired intracellular calcium buffering has been reported in transgenic mice overexpressing human α-syn, resulting in elevated calcium transients without corresponding changes in neuronal spiking activity^58^. Whether similar alterations in calcium buffering occur in V1 neurons in the PFF model remains unknown. Although we interpret the subtle changes in calcium transients observed in our study as reflecting alterations in neuronal activity, we cannot exclude the possibility that α-syn-induced changes in intracellular calcium dynamics contribute to these findings.

In addition, calculating the proportion of visually responsive neurons can vary substantially depending on the analytical criteria used. Using a mean response-amplitude threshold of 10% ΔF/F to any visual stimulus, similar to that used in a different study^36^, we identified 92.4% (**Fig. S1**) of L4 neurons as visually responsive in control mice at 3 MPI, compared with 83% reported in that study^36^ and 89 ± 7% observed in another study using the calcium indicator OGB-1 AM^59^. In contrast, our more statistically stringent correlation-based analysis for classifying cells identified 28.1% of active L4 neurons as visually responsive (**Fig. 1f**). These results highlight the influence of chosen analytical methods on functionally classifying cells. Finally, we observed a progressive decline in the percentage of visually responsive neurons in both control and PFF-injected Thy1-jRGECO1a mice after approximately 14 months of age (**Fig. S4**). This decline may reflect age-associated changes in calcium indicator reliability, or age associated changes in the visual system upstream of the visual cortex in this mouse line, limiting our ability to reliably assess visually evoked neuronal activity at 12-13 MPI. Further studies, using alternative methods for recording neuronal activity, will be needed to determine whether α-syn-mediated circuit dysfunction persists or progresses with even more prolonged exposure to α-syn pathology or at more advanced ages.

Together, across three independent cohorts of mice, involving two cortical layers and both early and late stages of α-syn pathology, our results reveal a reproducible circuit phenotype of increased visually responsive neurons. Similar increases in evoked cortical activity have been reported in other PFF mouse models. Increased spontaneous activity, enhanced whisking-evoked responses, and greater neuronal synchrony were observed in L2/3 of the somatosensory cortex 9 MPI following striatal PFF injection^32^. Likewise, in the primary motor cortex, increased neuronal firing rates during locomotion were observed following both cortical and striatal PFF injections as early as 6 weeks post-injection^33^. After striatal injection of PFFs, increased excitability of α-syn inclusion-bearing neurons has also been reported in the secondary motor cortex^31^. Together with these results, our findings suggest that α-syn-pathology may lead to a common mechanism of circuit dysfunction across different cortical regions, with increased neuronal activity and excitability. Such a phenotype could reflect cell-autonomous effects of aggregated α-syn, such as increased hyperpolarization-activated cyclic nucleotide-gated (HCN) channels^31^. Alternatively, we, and others, have found cortical neurons bearing α-syn aggregates are hypoactive^28,60^, suggesting that increased circuit activity in aggregate-free neurons might be compensatory, helping to preserve relatively stable population activity and circuit function. Future experiments will be required to disentangle these possibilities and explore region- and circuit-specific responses to α-syn pathology.

## Methods

### Experimental animals

All experiments followed the US National Institutes of Health guidelines for animal research, under an animal use protocol approved by the University of California, Los Angeles Animal Research Committee. Male and female mice were used, beginning at 7–12 weeks of age at the time of cranial window surgery or PFF/saline injections. All animals were housed in a vivarium with a reverse 12 h light/dark cycle in groups of 3–5 animals per cage. For in vivo imaging of L4 neurons, we crossed Scnn1a-Cre mice (JAX strain # 009613) to the TIGRE2-jGCaMP8s-IRES-tTA2-WPRE reporter line (JAX strain # 037952) resulting in Cre-dependent expression of jGCaMP8s in L4 Scnn1a-positive neurons. For in vivo imaging of L2/3 neurons, we used Thy1-jRGECO1a transgenic mice^55^ (JAX strain #030526). All mice were maintained on a C57BL/6J background.

### In vitro α-syn PFF generation

Full-length mouse α-syn (1-140) monomers were expressed in BL21 (DE3) RIL cells and purified according to previous protocols^61^. Mouse PFFs were generated by diluting purified α-syn monomers to 5 mg/ml in sterile Dulbecco’s PBS (Cellgro, Mediatech; pH adjusted to 7.0) and then incubating at 37°C with constant agitation at 1,000 r.p.m. for 7 days. The sedimentation test and thioflavin T-binding assay were used to verify α-syn fibrillization, as previously described^62^. The seeding potency of the sonicated PFFs was verified using a mouse primary cortical neuron culture assay. To confirm the formation of true pathological aggregates, we treated the cells with 1% Triton X-100 (TX) prior to fixation to remove soluble proteins, then performed immunofluorescence staining for α-syn aggregates using an anti-p-S129 α-syn antibody (BioLegend, #825701). The presence of these robust, Triton X-100-insoluble puncta confirmed that the sonicated PFFs possessed high seeding activity.

### PFF injection and Cranial Window Surgery

Mice were deeply anesthetized using 5% isoflurane followed by maintenance with 1.5– 2% isoflurane. For calcium imaging in L4 neurons, cranial window implantation^63,64^ and PFF stereotaxic injection were performed in the same surgical procedure. After removing the scalp and periosteum, a ∼3-mm-diameter circular craniotomy, centered ∼2.5 mm lateral to the midline and ∼0.5 mm anterior to the lambda suture was created using a pneumatic dental drill with an FG 1/4 drill bit (Kerr Dental) over the left V1. Using a microinjector (Neurostar) with a 33 g needle (Hamilton, 80408), 2.5 µL of freshly sonicated PFFs (2.5 µg/µl) were injected into each of three sites across V1 (0.5 mm anterior to lambda and 2 to 2.5 mm lateral to the central suture) at a rate of 200 nL/min followed by a 5 min waiting period to prevent backflow. A 3 mm coverslip glued to a 5 mm coverslip using an optical adhesive (Norland Products, catalog #71) was then placed over the craniotomy. The coverslip was gently pressed against the brain and was glued in place to the skull with cyanoacrylate glue (Krazy Glue) followed by black dental cement (OrthoJet, Lang Dental). A customized stainless-steel headbar was then attached to the skull using dental cement to allow subsequent fixation of the mouse onto the microscope stage.

For calcium imaging of L2/3 neurons, stereotaxic PFF injection and cranial window implantation were performed in separate surgical procedures in Thy1-jRGECO1a mice. Briefly, small burr holes were created over V1 using the same coordinates as mentioned above using a 30-gauge needle, and PFFs were injected with the above-mentioned methods through the burr holes. The scalp was then sutured closed. Ten months after PFF injection, a craniotomy was performed over V1, followed by cranial window implantation and headbar attachment as described above. For all mice, carprofen (5 mg/kg, i.p.; Zoetis) and dexamethasone (0.2 mg/kg, i.p.; Vet One) were injected for pain relief and mitigation of edema on the day of surgery and daily for the next 48 h.

### Two-photon imaging

In vivo imaging was performed using a Thorlabs Bergamo II microscope with fast galvo-resonant scanning mirrors, 14° collection optics with two high-sensitivity GaAsP photomultiplier tubes with green (525/50 nm) and red (607/70 nm) emission bandpass filters for jGCaMP8s and jRGECO1a respectively, and a 16x/0.8 NA objective (Nikon), coupled to an Insight X3 dual output Ti:Sapphire laser (Spectra Physics). The tunable line at 940 nm and fixed 1045 nm line were used to excite jGCaMP8s and jRGECO1a, respectively. During the recording periods animals were awake and stationary sitting in a cylindrical tube for comfort. The animals were habituated to head-fixation in the tube prior to imaging. Images of jGCaMP8s and jRGECO1a fluorescence were acquired with bidirectional scanning and frame averaging at an effective frame rate of ∼10 Hz (512 x 512 pixels field of view; 0.825 µm/pixel). For imaging L4 neurons, two to three focal planes at depths of approximately 280–400 µm were acquired from each mouse at all time points. For imaging L2/3 neurons, one to two focal planes at depths of approximately 200–250 µm were acquired. A series of standard drifting sinusoidal grating stimuli were generated with PsychoPy^65^ and displayed on a monitor positioned 15 cm from the mouse’s right eye as described previously^28^. We also recorded spontaneous activity with mice head fixed in front of a black screen for ∼300 seconds. L4 neurons were imaged monthly from 3 to 6 MPI. L2/3 neurons were imaged monthly from 11 to 13 MPI. Over time, mice were lost due to window opacification or bone growth (Table 1). The total number of neurons recorded, and the mean number of neurons recorded per field of view for visually evoked and spontaneous activity of jGCaMP8s and jRGECO1a are described in Tables 2-3 and 4 respectively.

**Table 1.** Number of mice used for L4 in vivo imaging.

| MPI | 3 | 4 | 5 | 6 |
|---|---|---|---|---|
| PFF | 20 | 18 | 15 | 14 |
| Saline | 20 | 15 | 14 | 13 |

**Table 2.** Number of neurons recorded from L4 in visually evoked conditions.

| **Visually evoked** |  | 3 MPI | 4 MPI | 5 MPI | 6 MPI |
|---|---|---|---|---|---|
| PFF | Total # neurons recorded | 14731 | 13639 | 13788 | 10144 |
|  | Average # neurons/FOV | 249.68 | 267.43 | 320.65 | 260.1 |
| Saline | Total # neurons recorded | 12979 | 13200 | 12531 | 10879 |
|  | Average # neurons/FOV | 202.8 | 286.96 | 298.36 | 302.19 |

**Table 3.** Number of neurons recorded from L4 in spontaneous conditions.

| **Spontaneous** |  | 3 MPI | 4 MPI | 5 MPI | 6 MPI |
|---|---|---|---|---|---|
| PFF | Total # neurons recorded | 21468 | 19897 | 18807 | 15670 |
|  | Average # neurons/FOV | 370.14 | 390.14 | 437.37 | 401.79 |
| Saline | Total # neurons recorded | 22387 | 20263 | 17592 | 15475 |
|  | Average # neurons/FOV | 344.42 | 440.5 | 429.07 | 442.14 |

**Table 4.** Number of neurons recorded from L2/3.

|  |  | **Visually evoked** | **Spontaneous** |
|---|---|---|---|
| PFF | Total # neurons recorded | 2317 | 2218 |
|  | Average # neurons/FOV | 110.33 | 123.22 |
| Saline | Total # neurons recorded | 2843 | 2886 |
|  | Average # neurons/FOV | 109.35 | 115.44 |

### 2P Imaging Analysis

Motion correction, image segmentation and calcium signal extraction were performed using the python 3.6 package Suite2P^66^. Non-rigid motion correction was performed on images from both cohorts of mice using the default settings. ROI detection from Scnn1a-jGCaMP8s mice was performed using the following parameters: tau (0.7), roidetect (1), sparse mode (1), denoise (1), spatial scale (1), connected (1), threshold scaling (1), max overlap (0.75), max iterations (20), high pass (100) and spatial hp detect (25). ROI detection from Thy1-jRGECO1a mice was performed followed by using tau (0.7), anatomical_only (3), diameter (20), cellprob_threshold (0), flow_threshold (1.5), pretrained_model (cyto) and spatial_hp_cp (0). Additional data analysis was performed in MATLAB. Neuropil extraction was performed by subtracting 0.7 times the neuropil fluorescence signal from somatic fluorescence signals. We calculated a modified Z score vector (Zf) from the fluorescence traces for each neuron as previously described^67,68^. We defined cells as active if the cell had at least 0.5 seconds (five consecutive frames) with Zf > 3 during the recording. The fraction of active cells was calculated as the ratio of the number of active cells to the total number of ROIs detected in Suite2P. To classify individual cells as visually responsive, we determined if cells showed time-locked responses to any visual stimulus using a probabilistic bootstrapping method as described previously^28,67^. Briefly, we calculated the correlation between the trace of all visual stimuli and the Zf vector from each individual cell and ranked the true correlation among a distribution of 1,000 correlations of scrambled traces of Zf and the visual stimulus trace. Cells were considered visually responsive if the true correlation was in the 99^th^ percentile of the distribution of scrambled correlation values.

Alternatively, we also tested an alternative metric to classify visual responsiveness described in a prior study of L4 neurons in V1^36^. We used the mode from the histogram of fluorescence traces as the baseline fluorescence (F_0_) and calculated activity as ΔF/F (%) = (F − F_0_) / F_0_ × 100. We then calculated the mean evoked response across 4 trials to each direction of displayed visual stimuli, with a cell is defined as visually responsive if its mean peak ΔF/F during any visual stimulus was above 10%.

To determine orientation and direction selectivity, modified Z-scores for each of the 32 individual visual stimuli were aligned to the onset of the visual stimulus and averaged across the four trials displayed for each stimulus direction. The area-under-the-curve (AUC) of the mean stimulus evoked trace for each stimulus direction was quantified as the trapezoidal integral of the modified Z-score vector over 1.5 s after stimulus onset. The preferred direction and orientation were identified as the stimulus direction or orientation evoking the largest AUC. The orientation selectivity index (OSI) and direction selectivity index (DSI) of each cell was calculated as:

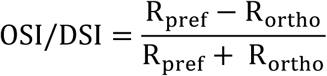

where *R_pref_* is the AUC of the mean response to the preferred orientation/direction and *R_ortho_* is the AUC of the mean response to the orthogonal orientation/direction. OSI/DSI values thus spanned 0 to 1, with an equal response to all orientations/directions having OSI/DSI = 0, and perfectly selective responses to only one orientation/direction having an OSI/DSI = 1. Tuning width was calculated using a previously described approach^69^. Briefly, tuning curves were generated for individual neurons by plotting the mean z-scored calcium responses to each stimulus orientation. A Gaussian function, as described by Akerboom et al.^69^, was then fitted to each tuning curve. Tuning width was defined as the width at half the maximum value of the fitted Gaussian. We then calculated the mean tuning width of neurons with OSI greater than 0.5.

For each neuron, we characterized spontaneous calcium transients using the “findpeaks” function in MATLAB with settings of “MinPeakHeight” = 4 and “MinPeakDistance” = 4 frames. The amplitude and frequency were calculated over the entire ∼300 second calcium trace. We also calculated the total AUC of the entire calcium trace. To determine the number of correlated cell pairs, we calculated the correlation between the Zf vectors from all possible cell pairs and ranked the true correlation among a distribution of 1,000 correlations of scrambled traces of Zf from the two cells. Cells were considered correlated if the true correlation was in the 99^th^ percentile of the distribution of scrambled correlation values. We analyzed pairwise synchronicity of cells and ensemble detection as in our prior work^28^. SØrenson-Dice correlation (SDC) of spike raster matrices from visually evoked and spontaneous conditions were first calculated as previously described^33^. To calculate average pairwise synchronicity across timepoints, we applied a bootstrapping approach, circularly shifting each cell’s spike train by a random time offset and repeating 1,000 times for all cells. Pairwise connections were considered significant if their observed synchrony exceeded the 99th percentile of the shuffled distribution. Ensemble detection was also performed as previously described^33^. The similarity index between cells was first calculated to define ensembles in which cells participated under visually evoked and spontaneous conditions. Ensemble stability was then quantified as the proportion of neurons in a given ensemble that participated in the ensemble during its reactivation.

### Immunohistochemistry

Mice were euthanized with isoflurane and transcardially perfused with PBS, followed by 4% PFA in PBS. After extraction, brains were post-fixed overnight in 4% PFA at 4°C, then washed and preserved in PBS at 4°C. To evaluate for α-syn pathology, 50 µm thick coronal slices were made using a vibrating microtome (Precisionary Instruments Inc, #VF-510-0Z). Brain sections were washed in PBS and blocked with 0.4% Triton-X-100 (Sigma-Aldrich, #X100-500ML), 3% fetal bovine serum (FBS) (Thermofisher, #10437028) and 3% Bovine Serum Albumin (BSA) (Prometheus, #25529) in PBS for 2 hours. Sections were then incubated with primary antibodies against S129-phosphorylated α-syn (Abcam, #ab51253) (1:1000) diluted in blocking solution (0.4% Triton-X-100, 3% FBS and 3% BSA in 1xPBS). Sections were then incubated with Alexa Fluor-conjugated secondary antibodies: Alexa Fluor 488 anti-rabbit (1:1000; Invitrogen, #A-11008) for Thy1-jRGECO1a mice and Alexa Fluor 647 anti-rabbit (1:1000; Invitrogen, # A-21244) for Scnn1a-jGCaMP8s mice. Sections were mounted onto charged glass slides (Genesee Scientific, #30-185) with mounting medium (Invitrogen, 00-4958-02). Images were acquired using a fluorescence microscope (Nikon ECLIPSE Ti2. Objective: 10x; excitation wavelengths: 470 nm and 640 nm; emission wavelengths: 530.5 nm and 701.5 nm for Alexa Fluor 488 and Alexa Fluor 647 respectively).

### Quantification of pS129^+^ α-syn aggregates

To quantify pS129^+^ α-syn aggregates in Scnn1a-jGCaMP8s mice, regions of interest (ROIs) corresponding to L4 were defined based on jGCaMP8s fluorescence in V1. To quantify the laminar distribution of pS129^+^ α-syn aggregates in Thy1-jRGECO1a mice in V1, ROIs corresponding to each cortical layer were drawn based on DAPI staining patterns and cortical depth using layer boundaries^70^ approximately defined relative to the pial surface as follows: L1 (0–90 µm), L2/3 (90-350 µm), L4 (350-450 µm), L5 (450-650 µm), and L6 (650-950 µm). Layer boundaries were further refined based on differences in DAPI^+^ nuclear density. In both mouse lines, ROIs were manually delineated using Fiji/ImageJ. Within each ROI, pS129-fluorescence images were manually thresholded to isolate pS129^+^ signals from background staining. The pS129^+^ area fraction was calculated by dividing the total thresholded pS129^+^ area by the total area of the ROI.

## Statistical Analyses

All data are plotted as mean +/-standard error of the mean (s.e.m), unless otherwise stated. Sample sizes were not based on *a priori* power calculations but are consistent with, or greater than, other studies in the field using similar techniques, including our own^68,71^. Within each cage, mice were randomly allocated to PFF or saline control groups such that both treatment groups were represented within the same cage. This allocation strategy was used to minimize potential confounding effects of cage-specific housing conditions. Experimenters were not blinded to treatment group during experimental procedures or data analysis. Statistical analyses were performed in MATLAB. Data were analyzed using parametric or non-parametric statistical tests, as indicated in the figure legends. To account for nested data (measuring multiple cells nested within individual mice) we used mixed effects models^72^ with cells nested within individual mice as a random effect. For experiments measuring percentage of visually responsive cells, we used GLME models with a binomial distribution. For other longitudinal analyses we used linear mixed effects (LME) models. For models with more than one fixed effect, ANOVA was used to test for overall significance of fixed effects. For fixed effects that achieved significance at the level of the ANOVA, *p* values for individual coefficients from the model were corrected for multiple hypothesis testing using the Benjamini & Hochberg procedure^73^ (# and *, *p* < 0.05; ## and **, *p* < 0.01; ### and ***, *p* < 0.001). In the figures, results are presented with *p* values for overall fixed effects shown as an inset on respective graphs, with *p* values for individual coefficients depicted adjacent to the respective data points where appropriate.

## Data Availability

The raw two-photon calcium imaging data supporting the findings of this study are available in Neurodata Without Borders (NWB) format through the DANDI Archive (RRID), under Dandiset ID 002043 (https://dandiarchive.org/dandiset/002043).

## Declarations

### Author Contributions

ATT designed and performed research, analyzed data, and wrote the manuscript; NZ performed research; CP designed research; WZ designed research, analyzed data, and wrote the manuscript. All authors have approved the final version of the manuscript and consent to its submission.

### Ethics approval and consent to participate

All experiments followed the US National Institutes of Health guidelines for animal research, under an animal use protocol approved by the University of California, Los Angeles Animal Research Committee. Other ethical approval was waived due to the nature of the study or the retrospective nature of the study.

### Conflict of Interest

The authors declare no competing financial or non-financial interests.

## Acknowledgements

We thank Ms. Sravya Gadepalli and Mr. Noe Cazares Jr for assistance with mouse breeding and colony management. We thank Drs. Baruc Campos, Sammy Alhassen, Noorhan Rahmatullah, ShanShan Qiao and Carlos Portera-Cailliau and Mr. Ryan Carney, Ms. Emily Li and Mr. Jacen Lopez for helpful feedback, constructive criticism, and advice.

This work was supported by National Institutes of Health grant 1R01NS129517-01, American Parkinson’s Disease Association research grant 1178689 and Dr. George C. Cotzias Memorial Fellowship 1268719, the UCLA Laurie and Steven C. Gordon Parkinson’s Disease Grant Program, and the UCLA David Binder Fund for Lewy Body Disease Research.

---

**Supplementary Figure 1:**
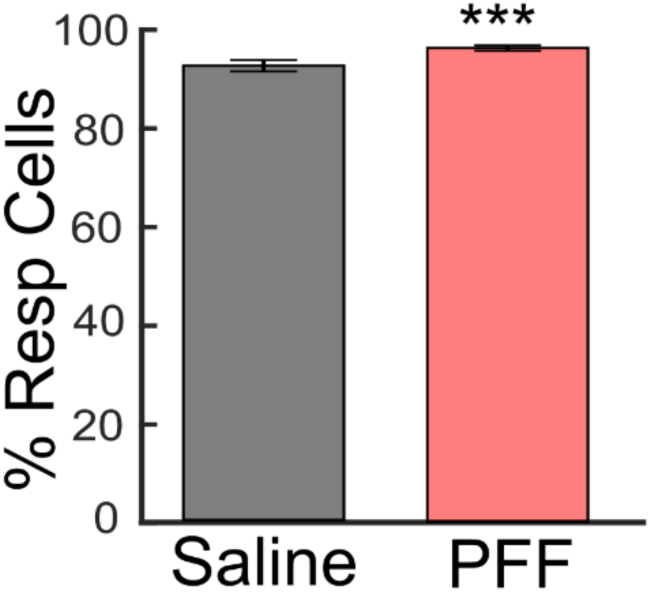
An alternative metric for classifying L4 neurons identifies a high percentage of visually responsive neurons. Percentage of visually responsive L4 neurons, classified according to the methods of Sun et al.^36^, in V1 for control (gray) and PFF-injected (red) mice. GLME binomial model, ANOVA for fixed effects of group (G, *p* = 6.25 x 10^-5^).

**Supplementary Figure 2:**
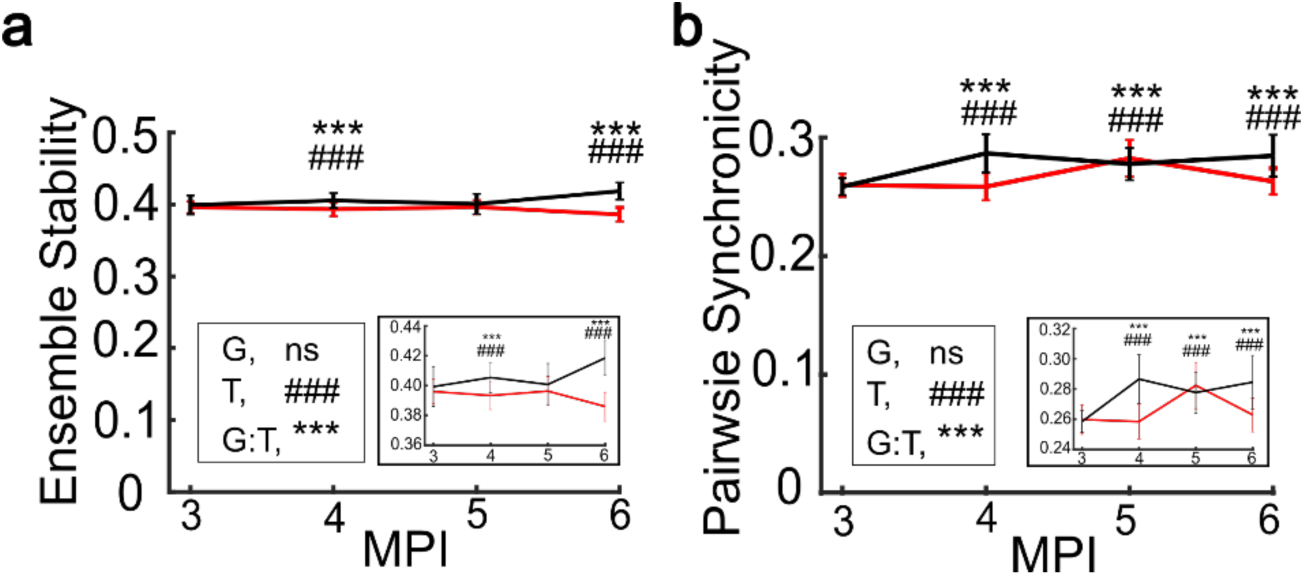
α-syn pathology causes minimal changes in ensemble stability and neuronal synchronicity of visually evoked activity. **a:** Stability of neuronal ensembles during visually evoked activity in control (gray) and PFF-injected (red) mice. LME model, ANOVA for fixed effects of group (G, p = 0.985), timepoint (T, ###, p = 9.68 x 10^-9^), and group-by-timepoint interaction (G:T, ***,p = 2.48 x 10^-10^). Significance for individual coefficients for timepoint (T) or group-by-timepoint interaction (G:T), corrected using B & H method, are indicated over corresponding data points in a-b ($, # and *, p < 0.05; ## and **, p < 0.01; ### and ***, p < 0.001). Individual timepoints show means ± s.e.m for data in a-b. Insets in a–b show the same data with an expanded y-axis to highlight subtle differences between groups. b: Pairwise synchronicity of neurons during visually evoked activity in control and PFF-injected mice. LME model, ANOVA for fixed effects of group (G, p = 0.501), timepoint (T, ###, p = 3.33 x 10^-162^), and group-by-timepoint interaction (G:T, ***, p = 7.62 x 10^-117^).

**Supplementary Figure 3:**
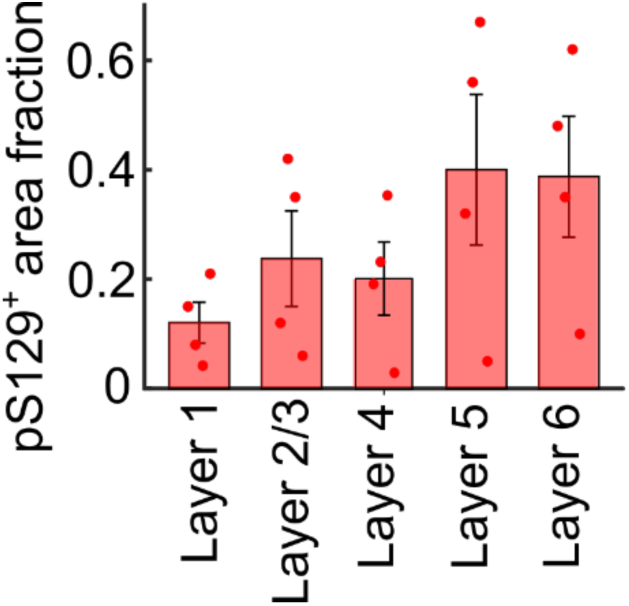
Distribution of pS129^+^ α-syn aggregates in V1 of Thy1-jRGECO1a mice at 13 MPI. Area fraction of pS129^+^ α-syn aggregates in each layer of ipsilateral V1 at 13 MPI. Bars show mean ± s.e.m., with data points for individual mice (n=4 mice) overlaid.

**Supplementary Figure 4:**
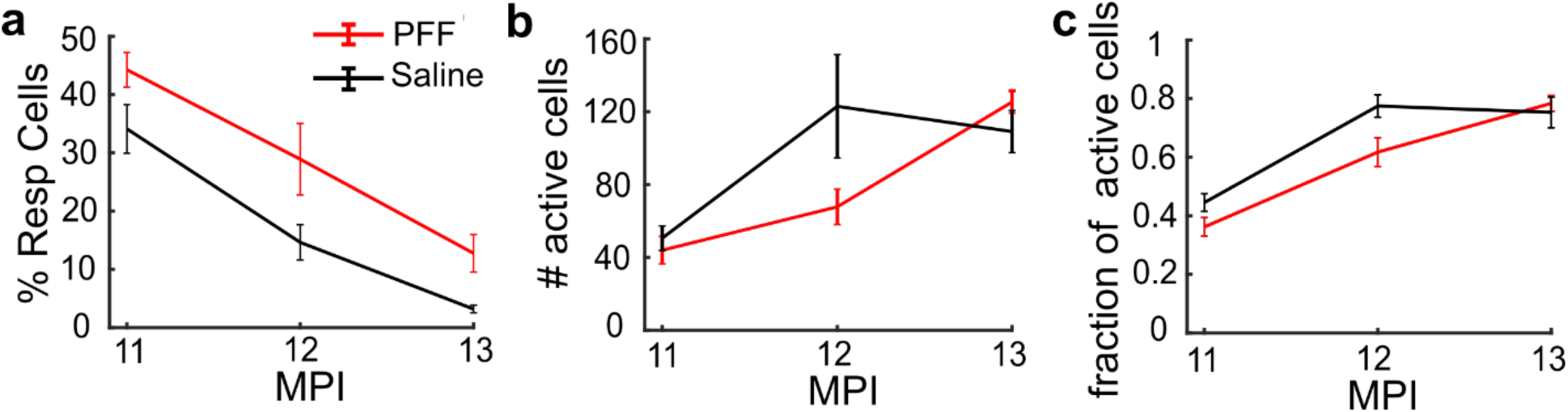
Changes in visual responsiveness and the fraction of active cells in L2/3 of V1 in Thy1-jRGECO1a mice over time. **a:** Percentage of visually responsive neurons over time in both PFF-injected (red) and control (gray) mice. **b:** The total number of active neurons per imaging FOV over time in both groups. **c:** The fraction of active neurons over all segmented neuronal somata over time in both groups. Data are presented as mean ± SEM.

**Supplementary Figure 5:**
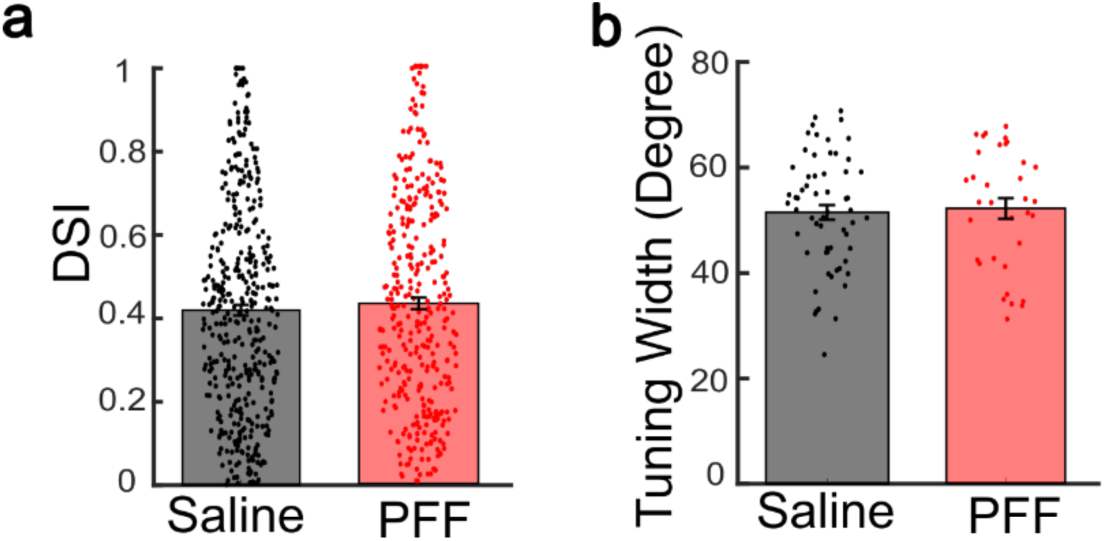
No change in direction selectivity or tuning width of L2/3 neurons in Thy1-jRGECO1a mice at 11 MPI. **a-b:** DSI (*a*) and tuning width (*b*) of L2/3 neurons in V1 in control (gray, n = 11) and PFF-injected (red, n = 11) mice at 11 MPI. LME model, ANOVA for fixed effects of group (G, *p* = 0.527 in (*a*) and p = 0.449 (*b*)). Dots shown for individual neurons (*a*-*b*).

## Notes

### Competing Interest Statement

The authors have declared no competing interest.

